# Towards a map of the universe of zinc-proteins: a structural classification of the zinc-binding sites of 1.3 million proteins

**DOI:** 10.64898/2026.12.23.776396

**Authors:** Cosimo Ciofalo, Leonardo Galeotti, Enrico Morelli, Claudia Andreini, Antonio Rosato

## Abstract

Zinc-binding proteins are widespread across the tree of life, yet the structural diversity of their metal-binding environments remains largely unexplored. Here, we leverage predicted protein structures and protein language models (PLMs) to investigate the structural organisation of the zinc proteome on a large scale. Across 1,715 representative proteomes, we identified 1,766,530 putative zinc-binding sites in 1,324,272 proteins. Site-centred PLM embeddings captured remarkable structural similarities among zinc-binding environments, even in proteins sharing limited overall sequence identity. Using such embeddings to cluster all detected sites, resulted in a median intra-cluster RMSD of 0.41 Å. 71.4% of the clustered sites corresponded to previously characterised zinc-binding environments, whereas 28.6% lacked a structural counterpart in the previous reference classification. These structural annotations were extended to over 900,000 proteins, revealing distinct patterns of zinc-binding motif abundance across evolutionary lineages. Our approach provides a large-scale structural atlas of the zinc proteome and opens new opportunities for exploring metalloprotein diversity across the tree of life.

## Introduction

Zinc is one of the most prevalent transition-metal cofactors in proteins, occurring across all domains of life and supporting a broad range of biological functions (1,2). This versatility stems from the chemical properties of Zn(II), which combines redox stability under physiological conditions with Lewis acidity and the ability to accommodate nitrogen, oxygen and sulfur donors in a variety of coordination geometries (3). In proteins, Zn(II) is predominantly coordinated by histidine, cysteine, aspartate and glutamate residues, forming sites with structural or catalytic roles (1,4). The properties of these sites depend on both the coordinating residues and their surrounding protein environment (5,6).

The functional composition of the zinc proteome varies across the three domains of life. Zinc-dependent enzymes account for a large fraction of bacterial and archaeal zinc proteomes, whereas eukaryotes contain a larger proportion of zinc-binding domains involved in gene regulation (2,7).

However, existing structural classifications of zinc-binding sites rely largely on experimentally determined protein structures [8], which cover only a fraction of the zinc proteome. The diversity of zinc-binding environments across the tree of life therefore remains largely unexplored.

The relationship between the local architecture of zinc-binding sites and the global structure of their host proteins is not necessarily straightforward. Similar coordination environments may be preserved despite extensive sequence divergence or occur within different protein folds (8,9). Conversely, proteins sharing similar global architectures may accommodate distinct metal-binding environments, highlighting the importance of exploring these relationships to understand the structural diversity of the zinc proteome. The availability of predicted protein structures through the AlphaFold Protein Structure Database (10,11), combined with structure-based predictors of zinc-binding sites (12,13), enables the exploration of the zinc proteome on an unprecedented scale. However, identifying large collections of putative zinc-binding sites raises the challenge of systematically comparing and organising them. Exhaustive pairwise structural comparisons become computationally impractical at this scale, requiring compact representations that retain biologically relevant information.

Protein language models offer a possible solution to this challenge. Trained on large collections of protein sequences, they generate residue-level representations that account for both amino-acid identity and sequence context (14,15). These representations enable the comparison of metal-binding sites while retaining information about their broader protein context, without requiring explicit structural alignments at the clustering stage.

Focusing on the representations of metal-coordinating residues provides an opportunity to investigate whether the sequence-derived information encoded by protein language models captures shared features of metal-binding environments, even when the corresponding proteins exhibit limited sequence similarity (16,17).

In this work, we use a site-centred representation to explore the universe of zinc proteins across a representative set of complete proteomes, one per taxonomic family, spanning the three domains of life. Starting from 1,766,530 predicted zinc-binding sites in 1,324,272 proteins from 1,663 proteomes, we investigate whether grouping sites in embedding space recovers shared structural features, how these groups relate to known zinc-binding environments, and how they are distributed across the tree of life. The resulting 4,031 groups are geometrically compact (median internal RMSD 0.41 Å), despite low sequence identity among their proteins. Of the clustered sites, 71.4% correspond to known zinc-binding site types, while the remaining 28.6% have no identified counterpart. Propagated through sequence clusters, these assignments reach 903,472 proteins, 68.2% of the dataset, of which 646,055 carry at least one site of a known structural type, revealing site types with markedly different distributions across the tree of life.

## Methods

### Proteome selection

All proteomes classified as Reference Proteomes in UniProt (18) (release 2024_04, accessed on 31 October 2025) were collected. Their taxonomic lineages were retrieved from the NCBI Taxonomy database (19) with pytaxonkit (20), a Python interface to TaxonKit (21). Proteomes were grouped by taxonomic family, and one representative per family was selected according to the Complete Proteome Detector (CPD) classification provided by UniProt. The CPD rates the completeness and quality of a proteome by comparison with proteomes of related organisms. CPD classes were ranked in this order: Standard, Close to standard (high value), Close to standard (low value), Outlier (high value), Outlier (low value), Unknown. When several proteomes of a family shared the best class, the proteome containing the largest number of proteins was retained. Proteomes without a family in their lineage were kept as individual representatives if classified as Standard. Organisms such as *Homo sapiens, Saccharomyces cerevisiae, Bacillus subtilis, Arabidopsis thaliana* and *Escherichia coli* were not selected as family representatives and therefore included in the dataset, due to their biological relevance.

### Structural models and zinc-site prediction

Within each proteome, identical protein sequences were first removed to eliminate sequence redundancy. The corresponding structural models were subsequently retrieved from the AlphaFold Protein Structure Database (10,22) (AFDB, release V6) and used as input for three structure-based metal-binding site predictors: Masters-of-metals (12) (MoM), Metal3D (23) (M3D), and Masters-of-metals2 (24) (MoM2). MoM and MoM2 were executed locally on a standard workstation, whereas M3D was executed on a GPU computing cluster due to its higher computational requirements. These computational constraints prevented the application of M3D to the entire proteome dataset. Due to its higher computational requirements, Metal3D was applied to approximately 10% of the proteomes, whereas MoM and MoM2 were applied to the entire dataset. For each protein, we retained up to five predictions per method using predictor-specific parameters that provided the optimal trade-off between precision and recall in a previous benchmarking study (25). As M3D predicts the position of the zinc ion rather than its coordinating residues, the predicted ions were placed in the corresponding protein models, and residues with at least one atom within 3.8 Å of each ion were considered coordinating residues. For all three predictors, redundant sites were removed by discarding those whose coordinating residues were entirely contained within larger sites

### Consensus sites and local structural confidence

A protein was classified as a putative zinc-binding protein if at least two predictors independently identified a common zinc-binding site. Consensus sites were defined through pairwise comparisons of the coordinating residues predicted by each method. Only intersections comprising at least three residues were retained to favour biologically plausible coordination environments (26,27). Duplicate residue sets and those entirely contained within larger sets were discarded. The remaining sets were assigned to the same site if their overlap coefficient was greater than or equal to 0.5, defined as

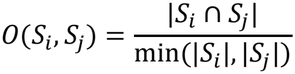

where *S*_*i*_ and *S*_*j*_ are two residue sets. Since all three predictors rely on the three-dimensional structure of proteins, a local confidence filter was applied to the AlphaFold models to ensure that predicted zinc-binding sites were located in regions of high structural confidence. For each set of coordinating residues, the site centre was defined as the centroid of the coordinating atoms. Local structural confidence was calculated as the mean pLDDT (28) of all protein atoms within 5 Å of the site center. Only sites with a mean local pLDDT ≥ 90 were retained for subsequent analyses.

### Taxonomic annotation

Each protein carries the lineage of its own proteome, from domain to species, retrieved as above (19,20). For the analyses, proteins were grouped into Domains and Kingdoms. The selection returns that 60% of representative proteomes belong to Eukaryotes, while the remaining 37% and 3% to Bacteria and Archaea respectively.

### Sequence redundancy reduction

To reduce sequence redundancy, the resulting set of putative zinc-binding proteins were clustered using the easy-cluster workflow of MMseqs2 (29,30) (version 18-8cc5c). Clustering was performed in a single step at 50% sequence identity and 90% coverage of both sequences. For each cluster, the protein with the highest mean pLDDT across its entire sequence was selected as the representative, together with all its predicted zinc-binding sites. Cluster membership was retained to allow subsequent propagation of the results to the complete dataset (see below).

### Site-centred protein language model embeddings

Residue embeddings were computed with the protein language model ESM-2 (14), in its esm2_t12_35M_UR50D version (12 transformer layers, 35 million parameters), from the last layer (480 dimensions) and on the whole protein sequence. Sequences longer than 1,022 residues, the input limit of the model, were replaced by a 1,022-residue window centred on the mean position of the first-sphere residues and shifted to contain the whole MFS. Each site was represented by the mean of the embeddings of its first-sphere residues:

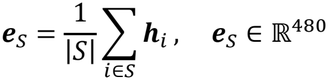

where S is the set of first-sphere residues and *h*_*i*_ the embedding of residue i. The site vector has 480 components whatever the size of the first sphere and retains the sequence context that the model encodes in each residue embedding. A protein with several sites contributes one vector per site.

### Clustering of the site vectors and structural validation

The site vectors were reduced with PCA to 50 principal components (31) and clustered with HDBSCAN (32) (Euclidean distance, min_samples = 5, min_cluster_size = 15). Sites labelled as noise were not assigned to any cluster. Clusters are defined in embedding space, that is, from sequence information alone, so their structural consistency was verified independently. Each site was represented by its minimal functional site (MFS) (27): the first coordination sphere plus every residue with at least one atom within 5 Å of an atom of a first-sphere residue. Within each cluster, the MFS of all members were superposed together with US-align (33) in multiple structural alignment mode. From the superposed coordinates, which share a common reference frame, the pairwise RMSD and the coverage over the aligned residues were computed for every pair of members. The internal RMSD of a cluster is the mean over all its pairs; its TM-score is that of the multiple alignment. Full-length sequence identity between the proteins of a cluster was computed with EMBOSS needle (34) over all pairs and averaged.

### Cluster refinement

The internal RMSD is an average over all pairs of members, and the same value can come from a single loose geometry or from two tight geometries that differ from each other. Each cluster was therefore tested for substructure. For each cluster, an average-linkage tree was built on its RMSD matrix and cut at increasing k (2 to 6; 2 to 40 for the three largest clusters) until exactly two branches each held at least 20% of the members. The split was accepted only if both subgroups were compact (internal RMSD below 2 Å), at least 2 Å apart (mean RMSD between subgroups) and each held at least 15 members, the HDBSCAN floor. Members outside the two subgroups were treated as noise.

### Cluster representatives

Each cluster, and each subgroup of a split cluster, was reduced to a single representative for the comparison with the reference sites: its medoid, the member with the lowest mean RMSD to all the others. In an earlier survey of the PDB, Andreini et al. (27) grouped the known zinc sites into 367 structural superfamilies, gathered in turn into ten structural clusters, seven pseudo-clusters and a number of unclustered superfamilies. To find out which of our representatives match these already described site types, their sites were rebuilt with the same definition used for ours. The authors chose one representative PDB structure per superfamily, 331 distinct entries in all. One reference MFS was cut around each zinc ion of these structures, 396 in total; where an MFS drew residues from several chains, these were written as a single renumbered chain. Each representative was then aligned with US-align to each of the 396 reference MFS. A pair was considered a match when the RMSD was at most 2 Å over at least 90% of the residues of the shorter MFS, the same threshold used within clusters. Among matching reference MFS, the one with the highest TM-score (the lower of the two normalisations) was assigned. The representative then took its classification: one of the ten structural clusters of Andreini et al., referred to here as motifs, one of the seven pseudo-clusters, or an unclustered (orphan) superfamily. Representatives without any match were labelled as having no known counterpart. Full-length sequence identity was computed in the same way between the proteins of representatives matching the same reference MFS.

### Propagation to the full dataset and Taxonomic analysis

Every site assigned to an HDBSCAN cluster takes the classification of that cluster’s representative: a motif, a pseudo-cluster, an orphan superfamily, or no known counterpart. Each of these sites belongs to a protein that is itself the sequence representative of an MMseqs2 cluster, so the classification was propagated in turn to every member of that cluster. Proteins were counted once per category; a protein with sites of different categories is counted in each. Each protein keeps its own lineage, so the members of an MMseqs2 cluster are counted in their own taxonomic groups rather than in that of their sequence representative. For each motif we report the share of its proteins in each of the six groups and its ratio to the share of that group among all zinc proteins of the dataset.

## Results

We analysed a representative dataset of 1,715 proteomes spanning the three domains of life, comprising a total of 23,689,740 proteins. An overview of the computational workflow and its main outcomes is provided in Figure 1.

**Figure 1.**
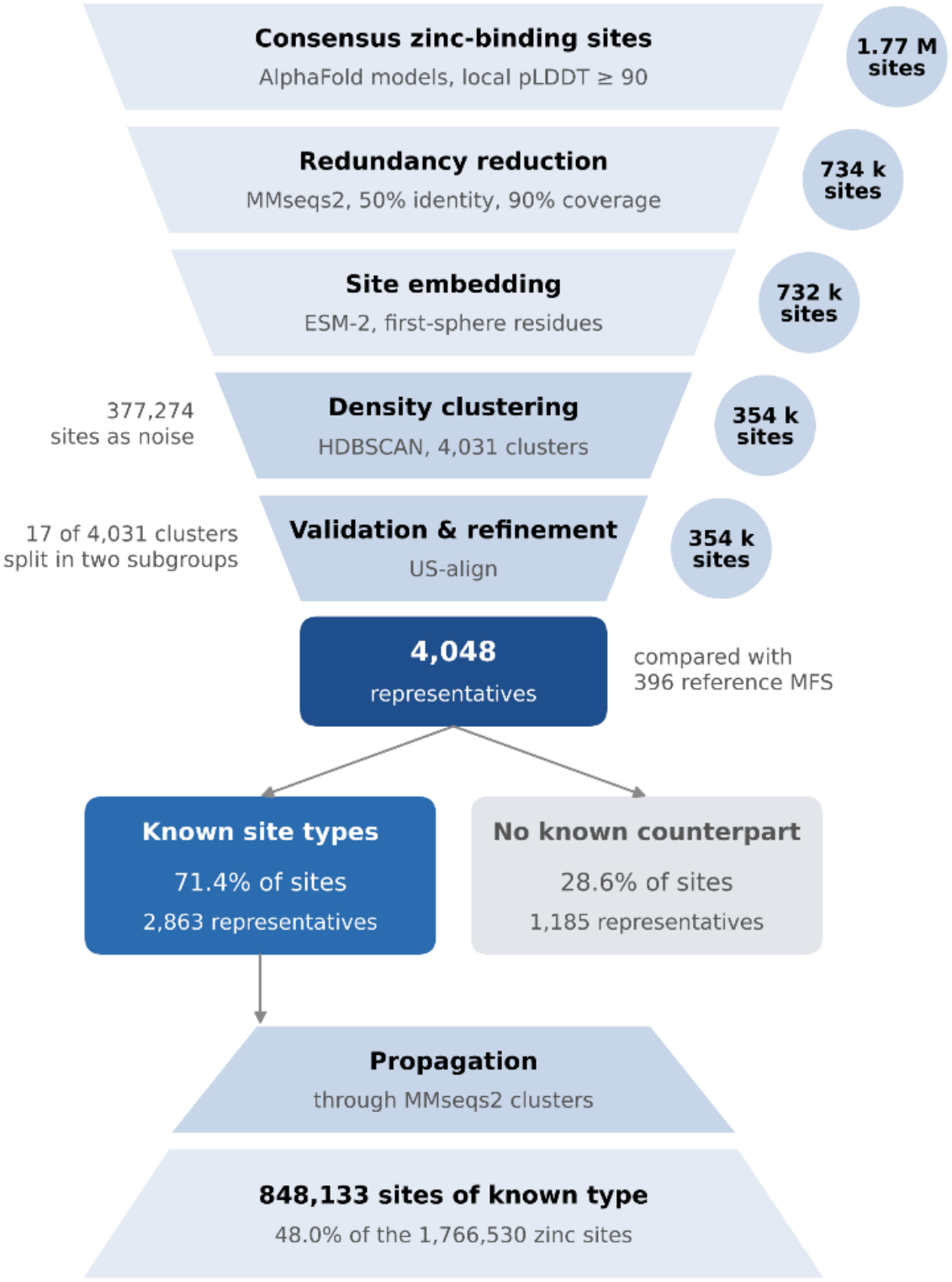
Overview of the computational workflow for the structural classification of zinc-binding sites. Following consensus prediction and local structural confidence filtering, sequence redundancy was reduced using MMseqs2. Zinc-binding sites from representative proteins were encoded using site-centred ESM-2 embeddings and clustered with HDBSCAN. The resulting clusters were structurally validated and refined using US-align. Cluster representatives were compared with reference minimal functional sites (MFSs), and structural annotations were propagated to the original dataset through MMseqs2 sequence clusters.

To identify putative zinc-binding proteins, we applied three structure-based metal-binding site predictors (MoM, MoM2 and Metal3D) to the protein models available in the AlphaFold Protein Structure Database. A protein was classified as a putative zinc-binding protein if at least two predictors agreed on the presence of a common zinc-binding site. This consensus approach identified 2,449,734 proteins, corresponding to 10.34% of all proteins analyzed.

Following the application of the local structural confidence filter (pLDDT ≥ 90), 1,324,272 proteins containing 1,766,530 predicted zinc-binding sites were retained, representing 5.59% of the initial dataset. At least one high-confidence zinc-binding site was identified in 1,663 of the 1,715 proteomes analysed. The majority of putative zinc-binding proteins (75.2%) contained a single zinc-binding site, with an overall average of 1.33 sites per protein across the dataset. Although proteins containing multiple sites accounted for only 24.8% of the zinc proteome, they contributed 770,598 sites, corresponding to 43.6% of the total. The relative abundance of putative zinc-binding proteins differed significantly across the three domains of life. Zinc-binding proteins accounted for 5.90%, 4.39% and 5.73% of the proteins analysed in Archaea, Bacteria and Eukaryota, respectively (Figure 2, Table 1). Bacterial proteomes exhibited the lowest relative abundance of zinc-binding proteins, whereas no significant difference was observed between Archaea and Eukaryota. These estimates are in close agreement with those previously reported by Andreini et al. (2) for Archaea (6.0%) and Bacteria (4.9%) using sequence-based approaches across 57 proteomes. A discrepancy was observed in Eukaryota, for which the previously reported estimate was 8.8%, compared with 5.73% obtained in this study.

**Figure 2.**
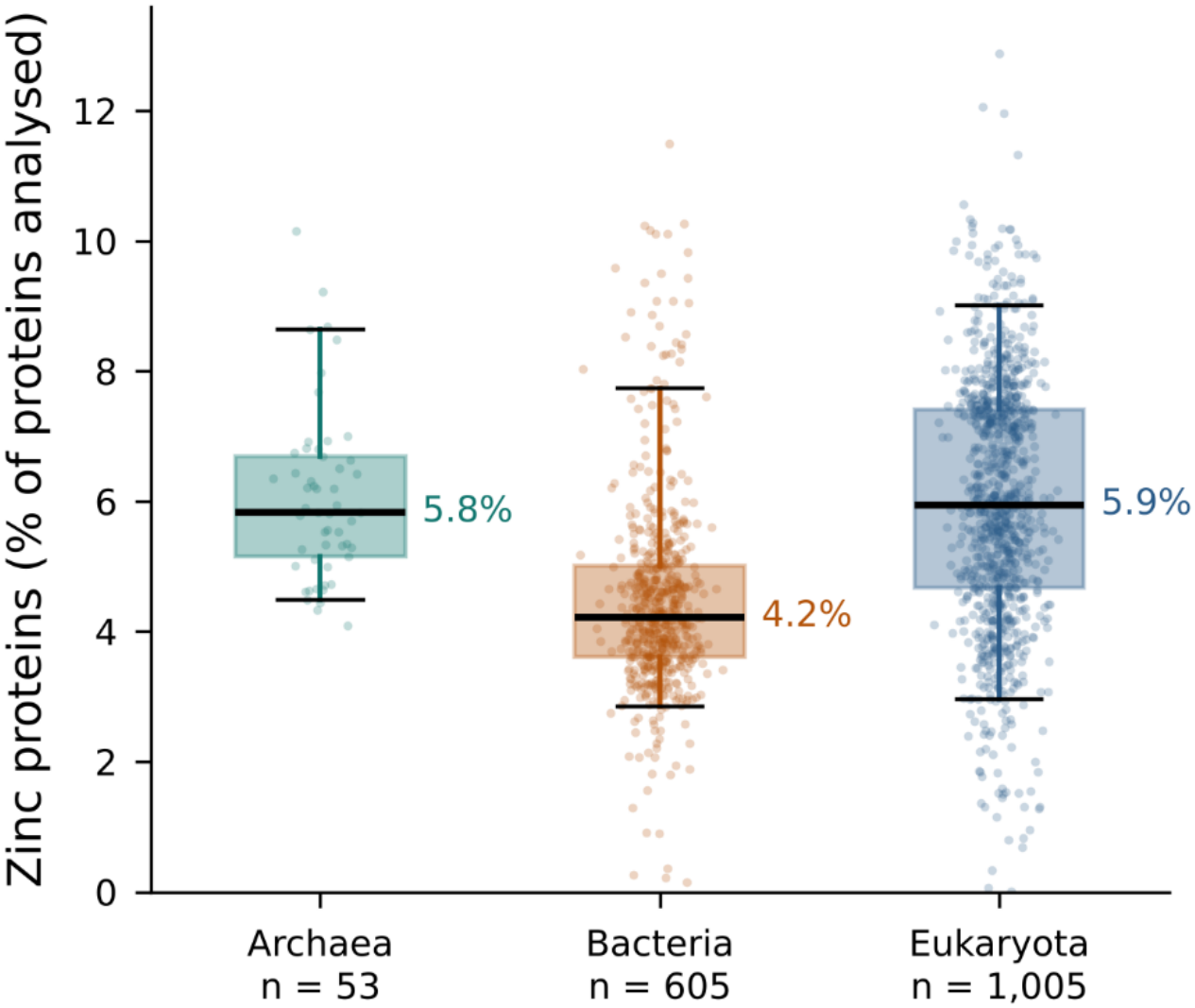
Distribution of putative zinc-binding proteins across the three domains of life. Percentage of proteins containing at least one high-confidence zinc-binding site in individual proteomes, grouped by domain. Boxes represent the interquartile range, horizontal lines indicate the median and whiskers extend to the 5th and 95th percentiles. Each point represents an individual proteome. Proteomes lacking high-confidence zinc-binding sites (n = 52) were excluded.

**Table 1.** The catalogue by domain. Percentages of zinc proteins are computed over all proteins analysed in that domain; the median per proteome is the median of the per-proteome shares, over the proteomes that contributed at least one site.

|  | Archaea | Bacteria | Eukaryota | Total |
|---|---|---|---|---|
| Proteomes analysed | 54 | 622 | 1,039 | 1,715 |
| Proteins analysed | 123,818 | 2,421,585 | 21,144,337 | 23,689,740 |
| Zinc proteins | 7,308 | 106,309 | 1,210,655 | 1,324,272 |
| Zinc proteins (%) | 5.90 | 4.39 | 5.73 | 5.59 |
| Median % per proteome | 5.8 | 4.2 | 5.9 | 5.17 |
| Proteomes with ≥ 1 site | 53 | 605 | 1,005 | 1,663 |

To investigate the structural diversity of the predicted zinc-binding sites, we first reduced sequence redundancy among the 1,324,272 putative zinc-binding proteins using MMseqs2. Clustering at 50% sequence identity and 90% coverage of both sequences yielded 554,515 sequence clusters. One representative protein was selected from each cluster, resulting in a non-redundant dataset of 733,685 zinc-binding sites. Of these, 1,991 sites were excluded prior to embedding generation: 1,807 due to residue mismatches between the protein sequence and the structural model at coordinating positions, 129 because at least one coordinating position fell beyond the end of the sequence, and 55 because the corresponding MFS spanned more than the maximum window of 1,022 residues. The resulting dataset comprised 731,694 zinc-binding sites from 553,099 proteins.

We next used protein language model embeddings to group zinc-binding sites based on their sequence-derived representations. Each site was represented by a 480-dimensional vector obtained by averaging the ESM-2 embeddings of its first-sphere coordinating residues. Following dimensionality reduction by principal component analysis (PCA), clustering with HDBSCAN identified 4,031 clusters comprising 354,420 zinc-binding sites (48.4% of the dataset). The remaining sites were classified as noise and excluded from subsequent analyses.

Since no explicit geometric information was incorporated into the site embeddings, structural similarity within each cluster was evaluated by superposing the corresponding minimal functional sites (MFSs) using US-align. The resulting clusters exhibited a high degree of structural conservation, with a median intra-cluster RMSD of 0.41 Å, a median alignment coverage of 100% and a median TM-score of 0.842. Overall, 60.5% of the clusters exhibited a mean intra-cluster RMSD below 0.5 Å, 90.4% below 1 Å and 99.6% below 2 Å (Figure 3a). Furthermore, 95.9% of the clusters exhibited a TM-score above 0.5.

**Figure 3.**
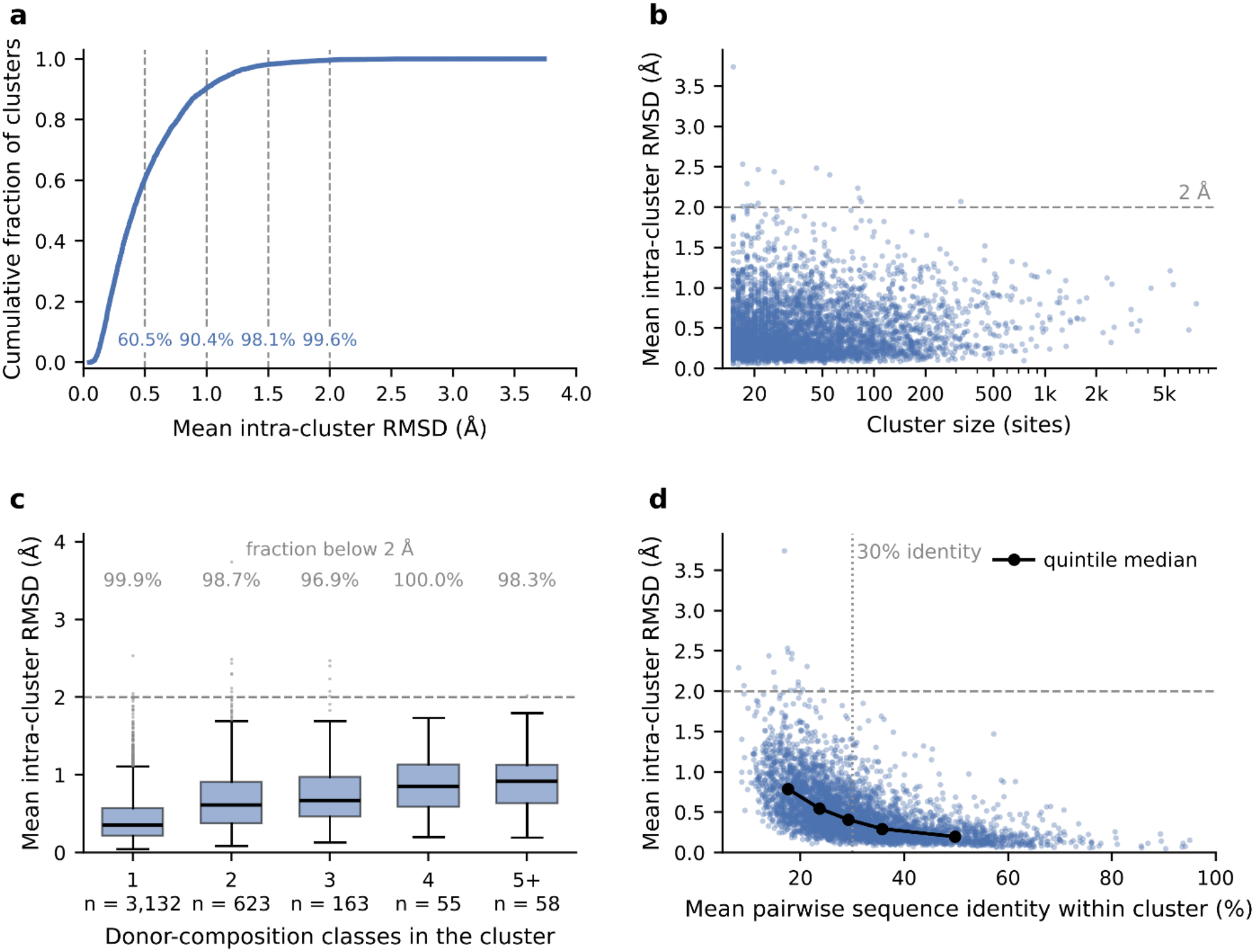
Structural conservation of zinc-binding environments within embedding-based clusters. Structural similarity was evaluated across 4,031 clusters using the mean pairwise RMSD of their minimal functional sites following multiple structural alignment with US-align. (a) Cumulative distribution of mean intra-cluster RMSD values. Dashed vertical lines indicate RMSD thresholds of 0.5, 1.0, 1.5 and 2.0 Å. (b) Mean intra-cluster RMSD as a function of cluster size (logarithmic scale). (c) Distribution of mean intra-cluster RMSD values according to the number of distinct donor compositions within each cluster. Percentages indicate the fraction of clusters with a mean intra-cluster RMSD below 2 Å. The number of clusters in each category is reported below the corresponding boxplot. (d) Relationship between mean intra-cluster RMSD and mean pairwise full-length sequence identity. Black points indicate the median RMSD within each sequence identity quintile. The vertical dashed line marks 30% sequence identity. Horizontal dashed lines in panels (b–d) indicate the 2 Å RMSD threshold.

Structural conservation was maintained across clusters of different sizes, with no appreciable correlation between cluster size and mean intra-cluster RMSD (Figure 3b). A moderate increase in structural variability was observed with increasing diversity of the first coordination sphere. The median intra-cluster RMSD increased from 0.35 Å in clusters containing a single donor composition to 0.92 Å in clusters containing five or more distinct donor compositions (Figure 3c).

To determine the extent to which local structural conservation was associated with global sequence similarity, we calculated the mean pairwise full-length sequence identity among proteins within each cluster. More than half of the clusters (2,127 out of 4,031, 52.8%), comprising 224,150 sites (63.2% of all clustered sites), exhibited a mean sequence identity below 30%. Despite this low sequence identity, 99.2% of these clusters exhibited a mean intra-cluster RMSD below 2 Å, with a median value of 0.60 Å (Figure 3d). A representative example is provided by a cluster comprising 30 C2H2 zinc-finger sites from 30 distinct proteins. Despite a mean pairwise sequence identity of only 19.2%, these sites exhibited a mean intra-cluster RMSD of 0.26 Å and a TM-score of 0.92. Structural refinement of the 4,031 initial clusters resulted in the subdivision of 17 clusters into two structurally distinct subgroups each, yielding a final set of 4,048 clusters comprising 354,371 zinc-binding sites. The structural medoid of each cluster was selected as its representative for subsequent analyses.

To identify previously characterised zinc-binding site types within our dataset, we compared the cluster representatives with the structural classification proposed by Andreini et al. (27). This classification encompasses 367 zinc-binding superfamilies, organised into ten structural clusters, seven pseudo-clusters and a set of unclassified superfamilies. From the 331 representative PDB structures, we extracted 396 reference MFSs using the same definition applied to the predicted zinc-binding sites.

Structural comparisons between the 4,048 cluster representatives and the 396 reference MFSs identified 2,863 representatives with a structural counterpart in the reference dataset, accounting for 71.4% of all clustered sites. The matched representatives exhibited a median RMSD of 1.07 Å and a median alignment coverage of 95.5%. Overall, 242 of the 396 reference MFSs were matched by at least one cluster representative. All ten structural motifs described by Andreini et al. (27) were identified in our dataset, together with six of the seven previously described pseudo-clusters and several unclassified superfamilies. The remaining 1,185 cluster representatives, accounting for 28.6% of all clustered sites, showed no structural correspondence to any of the reference MFSs under the adopted similarity criteria. Further characterisation of these sites was beyond the scope of the present study.

To support the propagation of structural annotations through MMseqs2 sequence clusters, we evaluated the structural conservation of zinc-binding sites in a stratified sample of 237 sequence clusters. The analysis was restricted to single-site proteins to ensure unambiguous correspondence between zinc-binding sites. The MFSs of up to ten proteins per cluster were superposed using US-align. The median intra-cluster RMSD was 0.14 Å, with 97% of the clusters exhibiting a mean intra-cluster RMSD below 1 Å and all clusters below 2 Å. These results support the conservation of zinc-binding environments within the sampled sequence clusters.

The structural annotation obtained for each embedding-based cluster representative was transferred to all sites belonging to the corresponding cluster. These assignments were subsequently propagated from the MMseqs2 representative proteins to all members of their respective sequence clusters. As a result, 903,472 proteins could be associated with at least one embedding-based site cluster, representing 68.2% of the original set of putative zinc-binding proteins. Among these, 646,055 proteins (48.8% of the original dataset) were associated with at least one previously characterised zinc-binding site type, while 294,205 were associated with at least one site cluster lacking a structural counterpart in the reference classification.

The fraction of putative zinc-binding proteins associated with at least one embedding-based site cluster varied across the three domains of life, reaching 69.1% in Eukaryota, 60.6% in Bacteria and 36.6% in Archaea (Table 2). Similarly, the fraction of proteins assigned to at least one previously characterised zinc-binding site type was highest in Eukaryota (50.1%), followed by Bacteria (35.9%) and Archaea (19.2%). Within Eukaryota, these assignments covered 54.3% of putative zinc-binding proteins in Metazoa, 51.4% in Viridiplantae, 38.0% in Fungi and 20.2% in the remaining eukaryotic lineages.

**Table 2.** For each taxonomic group, the table reports the number of predicted zinc-binding proteins, the number of proteins reached through the propagation of site clusters, and the number of proteins assigned to at least one known zinc-binding site type. Percentages refer to the total number of predicted zinc-binding proteins within each taxonomic group

|  | Zinc proteins | In a site cluster | With a known site type |
|---|---|---|---|
| Metazoa | 816,774 | 595,639 (72.9%) | 443,222 (54.3%) |
| Fungi | 188,240 | 110,202 (58.5%) | 71,533 (38.0%) |
| Viridiplantae | 160,674 | 116,121 (72.3%) | 82,637 (51.4%) |
| Other eukaryotes | 44,967 | 14,383 (32.0%) | 9,076 (20.2%) |
| Bacteria | 106,309 | 64,450 (60.6%) | 38,186 (35.9%) |
| Archaea | 7,308 | 2,677 (36.6%) | 1,401 (19.2%) |
| Total | 1,324,272 | 903,472 (68.2%) | 646,055 (48.8%) |

We then focused on the 646,055 proteins assigned to at least one known zinc-binding site type to investigate differences in the structural composition of the zinc proteome across taxonomic groups. Within each group, the relative abundance of each structural category was calculated as its proportion of all protein–site type assignments, counting proteins associated with multiple site types once per category (Figure 4).

**Figure 4.**
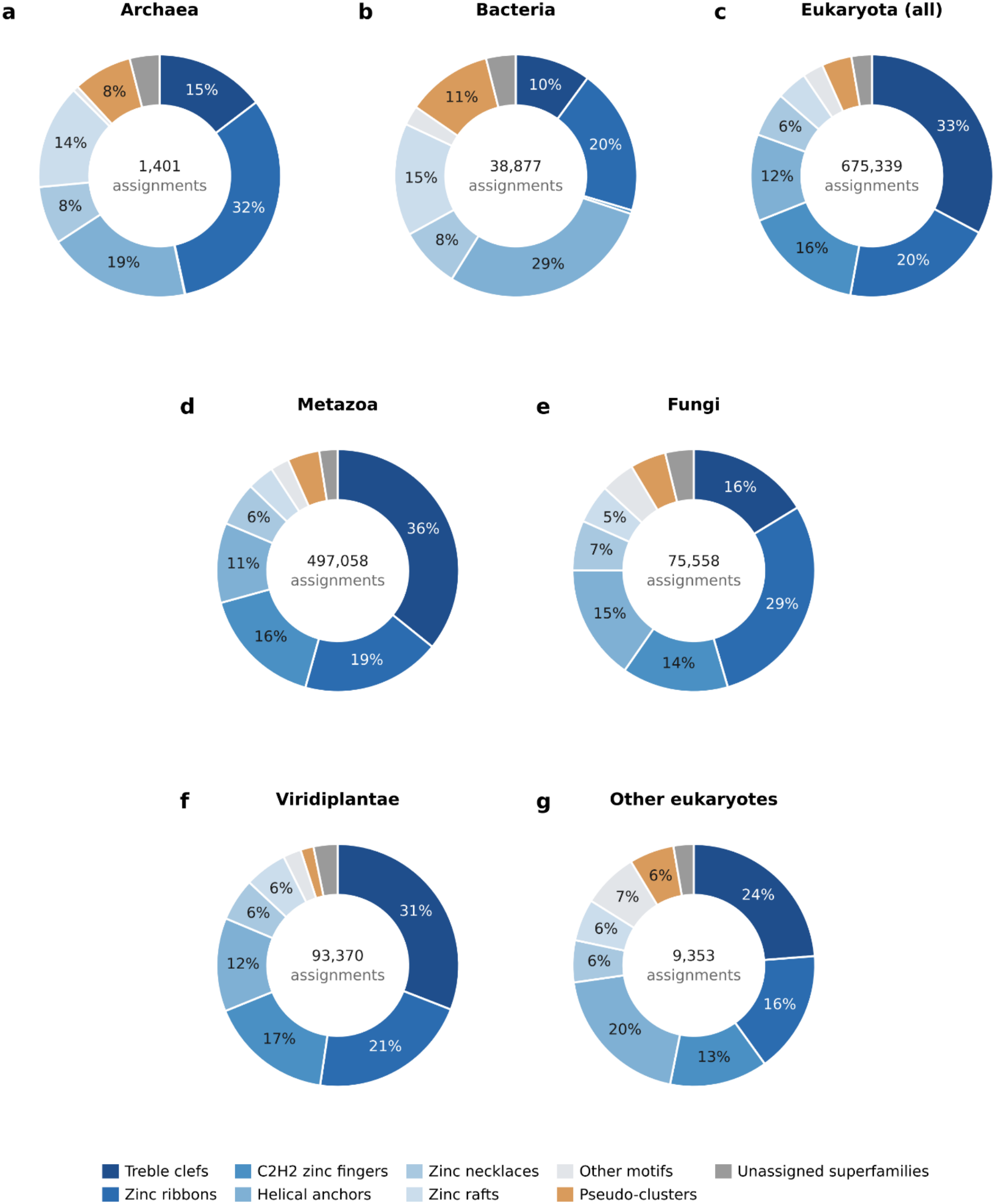
Relative abundance of zinc-binding site types across taxonomic groups. Donut plots show the distribution of structural category assignments following sequence-based propagation in (a) Eukaryota, (b) Metazoa, (c) Fungi, (d) Viridiplantae, (e) other eukaryotes, (f) Bacteria and (g) Archaea. Panel (a) combines the assignments reported in panels (b–e). Numbers at the centre indicate the total number of assignments within each taxonomic group. Proteins associated with multiple structural categories were counted once per category. Percentage labels below 5% are omitted for clarity.

Treble clefs were the most abundant motif in Eukaryota (33%), followed by zinc ribbons (20%) and C2H2 zinc fingers (16%). In Bacteria, helical anchors predominated (29%), followed by zinc ribbons (20%) and zinc rafts (15%), whereas zinc ribbons were the most abundant motif in Archaea (32%). C2H2 zinc fingers were nearly absent in both prokaryotic domains.

Within Eukaryota, treble clefs were the most abundant motif in Metazoa (36%), Viridiplantae (31%) and other eukaryotes (24%), whereas zinc ribbons predominated in Fungi (29%). C2H2 zinc fingers accounted for 13–17% of assignments across the four eukaryotic groups.

To investigate the preferential association of zinc-binding site types with specific taxonomic groups, we compared the taxonomic composition of each structural category with that of the 646,055 proteins assigned to at least one known site type.

Metazoa accounted for 74.7% and 78.9% of the proteins associated with C2H2 zinc fingers and treble clefs, respectively, whereas the contributions of Bacteria and Archaea were negligible. Zinc ribbons exhibited a broader taxonomic distribution, with Metazoa, Fungi, Bacteria and Archaea accounting for 64.1%, 15.3%, 5.3% and 0.3% of the associated proteins, respectively. Several structural categories were preferentially represented within specific eukaryotic lineages. In particular, Fungi accounted for approximately 20% of proteins containing Zn2Cys6 zinc fingers, compared with their overall representation of 11.1%. An even more pronounced enrichment was observed for the transferase-like pseudo-cluster, in which fungal proteins accounted for approximately 70% of the 67 associated proteins. Several structural categories were also enriched in prokaryotic proteins. Bacteria accounted for 17.4% of proteins containing zinc rafts, corresponding to an approximately threefold enrichment relative to their overall representation among proteins assigned to known site types (5.9%). Greater enrichment was observed for the endonuclease-like and half zinc ribbon pseudo-clusters, in which bacterial proteins accounted for 27.2% and 26.9% of the respective totals. Peptidase-like sites were also enriched in Bacteria (16.6%). Despite their limited representation in the dataset, Archaea were relatively enriched in zinc rafts and, particularly, in endonuclease-like sites. Overall, these results reveal distinct patterns of taxonomic distribution among zinc-binding site types, highlighting differences in the relative abundance of zinc-binding architectures across evolutionary lineages.

## Discussion

Previous structural classifications of zinc-binding sites have relied on experimentally determined protein structures, which represent only a fraction of the zinc proteome. By combining structure-based predictors with the extensive structural coverage provided by AlphaFold, we identified 1,766,530 putative zinc-binding sites in 1,324,272 proteins spanning the three domains of life. The use of site-centred PLM embeddings enabled the organisation of these sites into structurally coherent groups without requiring exhaustive pairwise structural comparisons. Despite the absence of explicit 3D information in the embeddings, the resulting clusters exhibited remarkable structural similarity, with a median intra-cluster RMSD of 0.41 Å. Furthermore, 71.4% of the clustered sites could be assigned to previously characterised zinc-binding environments, demonstrating the potential of our approach for large-scale structural classification.

The structural similarity observed within the clusters suggests that site-centred embeddings capture information beyond the identity of the coordinating residues. Although clusters containing a single donor composition exhibited the highest structural similarity, those containing multiple donor compositions remained structurally coherent. This suggests that the sequence context encoded by protein language models (14,15) may contribute to distinguishing and relating different metal-binding environments. Particularly noteworthy is the structural similarity observed among sites from proteins sharing limited overall sequence identity. More than half of the clusters exhibited a mean full-length sequence identity below 30%, yet almost all retained a mean intra-cluster RMSD below 2 Å. These observations highlight the potential of site-centred embeddings to identify local structural similarities that may not be apparent from global sequence comparisons.

Our estimates of the relative abundance of zinc-binding proteins in Archaea and Bacteria are in close agreement with those previously obtained using sequence-based approaches (2). The lower abundance observed in Eukaryota compared with the previous estimate (5.7% versus 8.8%) may reflect differences in taxonomic sampling, particularly in the representation of organisms with an extensive repertoire of zinc-binding domains involved in gene regulation (35), owing also to the small sample size of the previous study (2). Additionally, the stringent local structural confidence filter (average pLDDT of the site > 90) adopted in this study may contribute to this discrepancy by excluding genuine zinc-binding sites located in regions with intermediate pLDDT values **https://doi.org/10.1371/journal.pcbi.1011586**.

The structural classification revealed differences in the distribution of zinc-binding motifs across taxonomic groups. For example, the occurrence of C2H2 zinc fingers almost exclusively in eukaryotic proteins is consistent with the expansion of zinc-binding transcription factor families (36). The widespread abundance of treble clefs may instead reflect the functional diversity of this structural motif, which occurs in proteins involved in transcriptional regulation, chromatin organisation, protein–protein interactions and intracellular signaling (37). Conversely, zinc rafts and several other less common types were overrepresented in bacterial proteins, suggesting that different evolutionary lineages preferentially utilise distinct zinc-binding architectures. The number of superfamilies associated with a zinc-binding motif in the reference classification does not necessarily reflect its abundance across proteomes. Our approach complements existing structural classifications by providing quantitative information on the relative abundance and taxonomic distribution of zinc-binding motifs.

A substantial fraction of the identified zinc-binding environments remains uncharacterised. Approximately half of the sites entering the embedding-based analysis were not assigned to a cluster, while 28.6% of the clustered sites lacked a structural counterpart in the reference dataset. Further investigation of these sites may provide insights into previously uncharacterised zinc-binding environments and protein families. The coverage of our classification also varied considerably across taxonomic groups, with substantially lower values in Archaea and other eukaryotic lineages than in Metazoa and Viridiplantae. These differences may partly reflect the taxonomic composition of our dataset, which was designed to capture taxonomic diversity rather than to ensure an equal representation of the different taxonomic groups.

The catalogue presented here provides a computationally derived structural view of the zinc proteome. The consensus approach, the selection of predictor-specific parameters based on previous benchmarking results (25), and the stringent local structural confidence filter were adopted to strongly favour prediction reliability. While this conservative strategy may exclude genuine zinc-binding sites located in poorly modelled protein regions, it provides a basis for comparative analyses focused on high-confidence structural models of the sites. The high structural conservation observed within the sampled sequence clusters supports the reliability of annotation propagation across sequence-related single-site proteins. Nevertheless, the identification of a structurally plausible zinc-binding environment does not necessarily establish its metal occupancy under physiological conditions. Beyond providing a large-scale structural atlas of the zinc proteome, this approach offers a framework for investigating the relationship between metal-binding environments, evolutionary lineages and environmental adaptations. The taxonomic breadth of our dataset provides an opportunity to investigate whether specific zinc-binding motifs are associated with particular physiological or environmental conditions. Further characterisation of sites lacking known structural counterparts, together with the extension of this approach to other biologically relevant transition metals, may contribute to a broader understanding of metalloprotein diversity across the tree of life.

